# SOX9 upregulation at pre-migratory stages determines invasion/migratory potential in non-malignant and malignant cells

**DOI:** 10.64898/2026.12.12.773505

**Authors:** Indhujah Thevarajan, Maria F. Osuna, Natã Machado, Marcelo Falchetti, Eustolia Sauceda, Caylah Griffin, Bareun Kim, Sayra Briseno, Anthony T. Lopez, Luc Girard, Boning Gao, Mary Wight-Carter, Urooba Nadeem, John D. Minna, Edroaldo Lummertz da Rocha, Jihan K. Osborne

## Abstract

Cell migration and invasion are required for proper wound-healing, differentiation, and regeneration. Our previous, phenotypic screens for migratory potential in non-malignant and malignant cells revealed that non-malignant cells migrated more robustly than cancer cells from the same tissues, leading us to investigate which gene regulatory programs could be responsible. We found gene signatures associated with high epithelial-mesenchymal plasticity and basal cell identity were the most significant after inflammation and immune response. RNA-sequencing of >50 human bronchial epithelial (HBEC) and human small airway epithelial cells (HSAEC) from patient biopsies, revealed SOX9 (classically associated with alveolar lineages) was significantly expressed in the HBECs. SOX9 expression was rearranged to the leading edge of migrating cells upon injury and loss of SOX9 led to significantly decreased invasion in non-malignant and malignant pancreatic cells and lung carcinoma cells but not the normal HBEC cells tested. Finally, using mouse models of tumorigenesis driven by mutant KRAS in Sox2+ cells, we found the resulting tumors were adenocarcinomas that with additional heterozygous loss of Sox9 in the epithelium were unable to form tumors when both alleles were present. Here, we identify expression of SOX9 in human non-malignant cells is required for wound-healing, important for basal cell identity, and critical for KRAS-driven lung adenocarcinomas that arise from bronchiolar regions.

## Background

Life is dependent on the fundamental process of cellular locomotion for proper embryonic development, regeneration, and wound healing. Cytoskeletal rearrangements and signaling cascades potentiate cell migration via transcriptional and translational activation; immune recruitment; extracellular matrix remodeling; and shifting of energy/metabolic requirements (Ananthakrishnan and Ehrlicher 2007; Simpson et al. 2008; Trepat et al. 2012; Lynch et al. 2018; Zhang et al. 2018; DeCamp et al. 2020; Bressan and Saghatelyan 2021; De Marzio et al. 2021; Eming et al. 2021; Qin et al. 2021a; Qin et al. 2021b). Disease circumstances like tumorigenesis co-opt many if not all the cellular processes described above to facilitate metastasis, the primary cause of cancer-related death. Genes required for embryonic morphogenesis are frequently appropriated by cancer cells to enhance drug resistance, dormant/quiescent states, and metastasis (Adams et al. 2016; Filbin et al. 2018; Domenici et al. 2019; Gupta et al. 2019; Tao et al. 2019; Lee et al. 2021; Lu and Lu 2021; Vilchez Mercedes et al. 2021; Balachandran and Narendran 2023).

In metazoan embryos early developmental transitions from a single-layered blastula (blastocyst, in humans) to the compound, multilayered gastrula, require morphogenetic cellular movements. Gastrulation produces the three germ layers of the ectoderm, mesoderm and endoderm from the epithelial epiblast cells and potentiates organogenesis(Muhr and Ackerman 2022). Epithelial mesenchymal plasticity (EMP, revised terminology from epithelial-mesenchymal transition/EMT by International Association–TEMTIA)(Yang et al. 2020) was originally reported as a developmental process during gastrulation, whereby a portion of epithelial cells transdifferentiate into mesenchymal cells to move to distant embryonic sites. Pre-gastrulation, epiblast cells move first to form the primitive streak and determine the anterior-posterior axis of the embryo along which the epiblast-destined epithelial cells undergo EMP to delaminate and migrate. The pioneer transcription factor, Sox9 has critical roles developmentally during the formation of all three germ layers, ectoderm (Yang et al. 2023), mesoderm (Cheung et al. 2005; Fuglerud et al. 2022), and endodermal lung and pancreas (Seymour et al. 2007; Chang et al. 2013; Rockich et al. 2013).

While the mouse lung has been used as an applicable alternative to study human lung development, regeneration and disease, unfortunately there are significant differences between the mouse and human lung composition. Recently, single-cell sequencing of over 75,000 cells from the human lung revealed close to 17 distinct molecular cell types present in humans that are not present in mice (Travaglini et al. 2020). Furthermore, several studies have demonstrated that unlike in the mouse lung, human distal tips express both SOX2 and SOX9 (Nikolic et al. 2017; Danopoulos et al. 2018; Sun et al. 2022). Finally, basal cells, which act as resident stem cells of both human and mouse airways, are dispersed throughout the human lung but restricted to the trachea in the mouse. In our current study, we found that SOX9 is expressed in HBECs, controls invasion and migration in the human lung and pancreatic carcinoma cell lines, as well as normal wound-healing in non-malignant pancreatic cells. Interestingly, we found that heterozygous loss of Sox9 in mutant KRAS expressing cells prevents lung adenocarcinoma but not stomach squamous tumor formation.

## Results

### RNA-sequencing of normal and cancer cells during migration

While conducting phenotypic screens for the migratory potential of non-malignant cells (referred to henceforth as normal cells, because they do not form tumors in immunocompromised mice(Ramirez et al. 2004)) and malignant cells, we found that normal cells have higher migratory potential than their cancer counterparts (Kim et al. 2023; Kim et al. 2026). We previously detected normal lung cells regardless of media used were more robust migrators than the lung cancer cells (Kim et al. 2023). To achieve a better understanding of why, we conducted RNA-sequencing of the cell line pair HBEC30UI/KT (human bronchial epithelial cells) and HCC4017 originally isolated from a 62-year-old female smoker with a stage 1A lung tumor and no metastases present at diagnosis (Kim et al. 2013) (Fig.1A and Supplemental Fig.1A). HCC4017 is the matched malignant cell line with the non-malignant unimmortalized primary HBEC30UI, and the immortalized HBEC30KT (immortalized via CDK4 and hTERT overexpression) cell line. Using these cell lines allowed us to compare cancer and normal cells from an isogenic background. To gain a better understanding of how normal cells were able to outcompete cancer cells (grown in RPMI 1640 with 5% FBS, R5), we adapted cancer cells to normal cell growth media (KSFM supplemented with 2% FBS, K2 to keep cells alive). RNA-sequencing of nonmalignant and malignant cells grown (in either R5 or K2) at confluency (No scratch, NS), wound induction (T=0), and wound closure (T=24 or T48) revealed more than half of the differentially expressed genes (DEG) that increased in cancer cells related to the biological processes (BP) of inflammation and/or immune response (Fig.1B). Interestingly, top enriched Hallmarks of DEG not associated with inflammation and/or immune response were related to epithelial-mesenchymal plasticity (EMP) (Fig.1B). However, DEG that increased in normal cells correlated with a strong epithelial/basal stem cell signature (including genes associated with keratinization and keratinocyte differentiation, such as KRT5/14 (Supplemental Fig. 1A) and enriched Hallmark genes of cholesterol biosynthesis and oxidative phosphorylation, which suggests a link between normal epithelial state and cholesterol homeostasis (Fig.1B). Given the revised nomenclature and controversy surrounding EMP, one of the several processes that engages in phenotypic plasticity, we investigated how a dynamic EMP gene together with a basal signature could regulate migratory potential.

**Figure 1.**
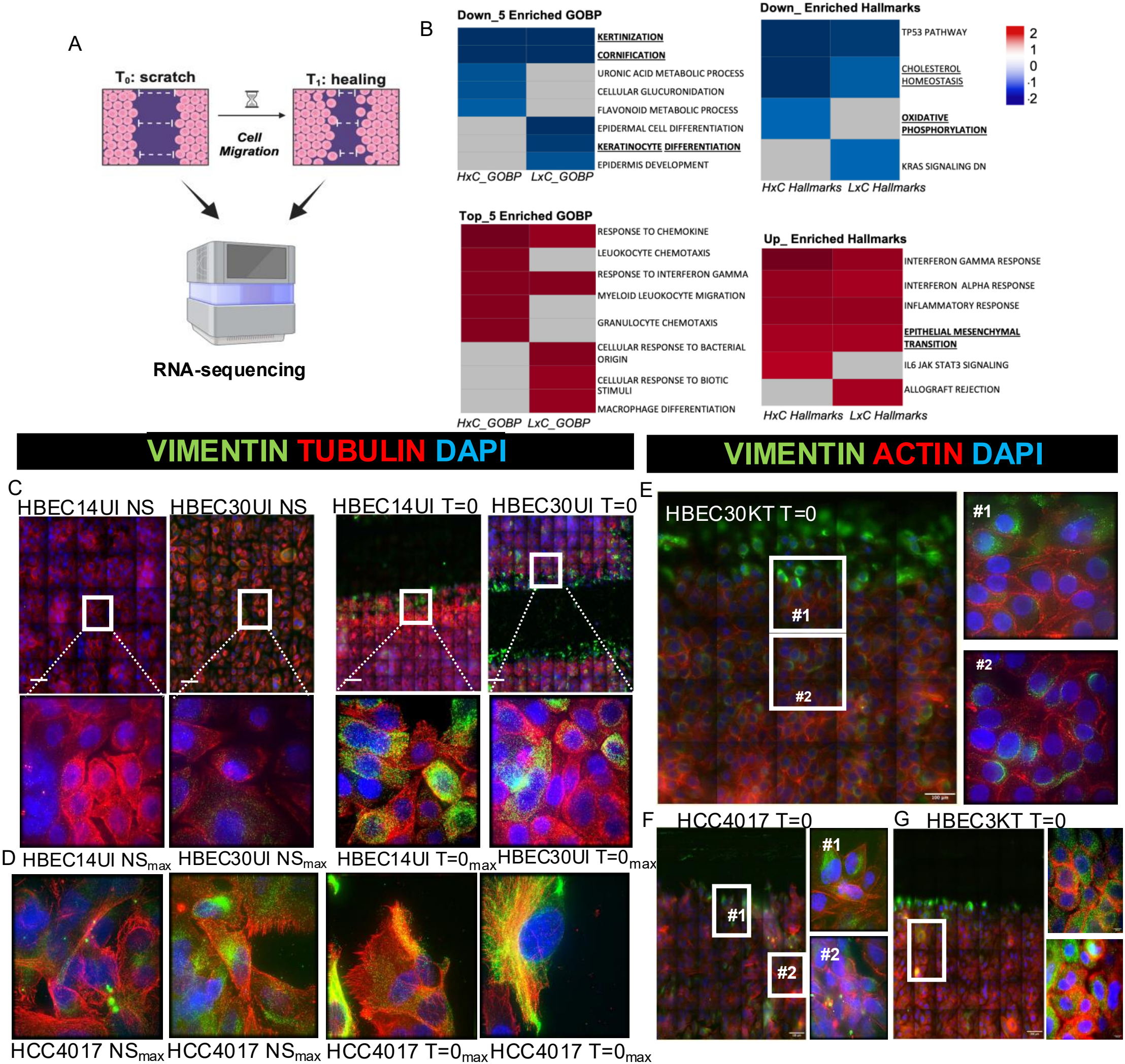
Similar cytoskeletal properties utilized by both malignant and non-malignant cells. A) RNA-sequencing experimental flow. Image made in BioRender. B) Heat map of genes signatures from biological process-gene ontology (GOBP) and enriched Hallmarks from our RNA-sequencing of cells at confluence(NS), wound induction (T=0) and wound resolution (T=24). C) (Top) Snap-shot images of primary-unimmortalized cells (UI), HBEC14UI and HBEC30UI representing tiled whole field-of-view of cells fixed at confluency a) (no wound; NS) and wound-induction b) (time zero; T=0). Images of boxed and surrounding areas. (Bottom) Images of boxed areas in top panel in C) D) HCC4017 (NS) and T=0 of two different areas. E-G) Snap-shot images of HCC4017, HBEC30KT, and HBEC3KT taken of cells fixed at T=0 post-wounding. High-resolution images were taken of boxed areas (#1 and #2) then deconvolved using SoftWoRx tools for OMX imager. T=0 taken at high resolution magnification (60X). Z-projection analysis of images were created by applying MAX INTENSITY projection methods to compile all pixels within the Z-stack in ImageJ. Fixed cells were stained for VIMENTIN, tubulin C-D) or phalloidin (E-G; actin). Scale bars = 100µm. All immunofluorescent images were done a minimum of n=3 independent experiments in of HCC4017 and HBEC30KT cell lines.

### Non-malignant and malignant cells engage the same cytoskeletal factors

The biophysical and biochemical interactions that govern cell migration include mechanosensory and bioenergetic signaling that potentiate cytoskeletal rearrangements. Due to the complex nature of cell migration, driven primarily by rearrangements of the microfilaments (Actin), microtubules (Tubulin), and intermediate filaments we first investigated potential differences in the migration machinery of the cell. Experimentally, the normal cells used were primary unimmortalized cells, denoted with ‘UI’ while the immortalized cells denoted ‘KT’, were made using stable lentiviral expression of CDK4 and hTERT (Ramirez et al. 2004; Sato et al. 2013). We observed the cytoskeleton proteins were all similarly engaged at wound induction regardless of disease state (Fig. 1C-1G and Supplemental Fig. 1B-1E). Interestingly, we observed the intermediate filament, Vimentin, which is required for wound-healing (Menko et al. 2014; Cheng et al. 2016; Peuhu et al. 2017) and commonly associated with EMP, was induced at the wound induction in the primary and immortalized non-malignant cells (Fig. 1C and 1E). The cancer cell line HCC4017 upregulated Vimentin even before the wound was made, however like the normal cells, rearranged its expression to the leading edge at wound induction (Supplemental Fig. 1C and 1E). The normal primary lung cells, like the normal lung immortalized cells which, did not express Vimentin, rearranged their Vimentin expression to the leading edge at wound induction (Fig. 1C and 1E and Supplemental Fig. 1C). Previously, Vimentin was found to specifically engaged the actin cortex during normal cell mitosis (Duarte et al. 2019). Similarly, we found actin engaged with the actin cortex along the metaphase plate in our cancer cells as well (Supplemental Fig. 1E). Together, these data indicate both non-malignant and malignant cells engage all members of the cytoskeleton to initiate migration, similarly and additionally rearrange the EMP– intermediate filament factor, Vimentin to the wounded edge to aid migration.

Consequently, we examined the spatiotemporal expression of the established indicators of epithelial (E-cadherin) to mesenchymal (Vimentin) plasticity in normal epithelial cells of the lung– HBEC30UI and the pancreas–immortalized human pancreatic ductal epithelial cells (HPDE H6c7) (Supplemental Fig. 1C-1D). Like the lung, pancreatic epithelial cells also upregulated Vimentin at wound induction and downregulated its expression upon wound closure (Fig. (1C, 1E, and 1G; Supplemental Fig. 1C-1D). After examining the normal cells, we investigated the dynamics of Vimentin in the epithelial cancer cells (i.e. carcinomas). We made a fascinating observation that the cell fate composition of the HCC4017 cells grown to confluency in RPMI+5% FBS was made up of equal parts epithelial, E-Cadherin+ colonies and mesenchymal, Vimentin+ clusters (Supplemental Fig. 1C). Not quite as dramatic as the HCC4017 cells, we observed that the primary pancreatic cells, PANC1 also established smaller clusters E-Cadherin+ colonies at confluency, but the liver metastatic clone, PANC1-C5LM2 did not (Supplemental Fig. 1F). Furthermore, unlike the lung carcinoma and the normal cells, the PANC1 parental and metastatic line, did not specifically upregulate Vimentin to the leading edge (Supplemental Fig. 1F). Finally, we acquired a synchronous primary lung (NCI_H2085) and metastatic (NCI_H2086) adenocarcinoma pair taken from the same patient. Interestingly H2085, at confluency was mostly E-Cadherin+ with a few individual cells not clusters that were Vimentin+ (Supplemental Fig. 1G). Unlike the primary tumor cell line, we observed no clusters or single cells with Vimentin positivity in the lymph node metastatic cell line, H2086 (Supplemental Fig. 1G). Together, these data indicate both non-malignant and malignant cells have the potential to shift the dynamics of the expression of Vimentin at and during migration. However, these dynamic alterations of Vimentin expression may not be required in all carcinomas of the lung as we observed no upregulation or rearrangements in the H2085 or H2086 cell lines, indicating EMP is not required for their migration.

### Validation of protein expression of genes in EMP/epithelial/basal stem cell signature

To gain a better understanding of the human basal cell signature that we observed during migration, we analyzed RNA-sequencing data from HBEC cells isolated from >20 patient lung biopsies from the bronchi and 30 patient lung biopsies from small airway epithelium cells (HSAEC) that exist at the bronchoalveolar duct junction (BADJ). Isolated tissues were received from the operating room within a period of 2-8 hours, were subsequently shown to be histologically free of lung cancer for tumor bearing patients and lack grossly visible bronchi, for identification of HSAECs, and similarly resected portions of large airways containing visible bronchi for HBECs. First, we analyzed several well characterized markers of various cell types of the adult mouse and human lung (Fig. 2). In the mouse, proximal lung progenitors express Sox2, while Sox9-expressing cells reside at multipotent distal tips (Alanis et al. 2014) (Fig. 2A). In the developing human lung SOX9 is still restricted to the distal tips, but SOX2 is expressed in the stalks and tips (Danopoulos et al. 2018; Sun et al. 2022). As expected HSAECs expressed genes found in bronchoalveolar regions of the adult mouse (post-injury) (Zuo et al. 2015; Ray et al. 2016) and human lungs such as *KRT5* and *TP63* (Supplemental Figure 2). We found genes shown to be important for adult alveolar cell identity were also significantly enriched in the HSAEC cells, such as *SFTPB* and *NKX2-1* (Fig. 2B and 2C)(Winslow et al. 2011; Hawkins et al. 2017; Toth et al. 2023). No differences in the gene expression of *SNAI2* (known to be a transcriptional co-regulator with Sox9 in mammary stem cells(Guo et al. 2012)) or *ETV5 (*which also regulates the multipotency of distal lung tips during branching) was observed (Fig. 2D). Next, we found two interesting observations, 1) *SOX9* was significantly more expressed in the HBECs than the HSAECs and 2) *SOX9* was more highly expressed than *SOX2* in the HBECs (Fig. 2B). Taken together we found expression of human *SOX9* mRNA associated with HBECs more than HSAECs. Next, we investigated protein localization of genes that made up the basal cell signature associated with migration.

**Figure 2.**
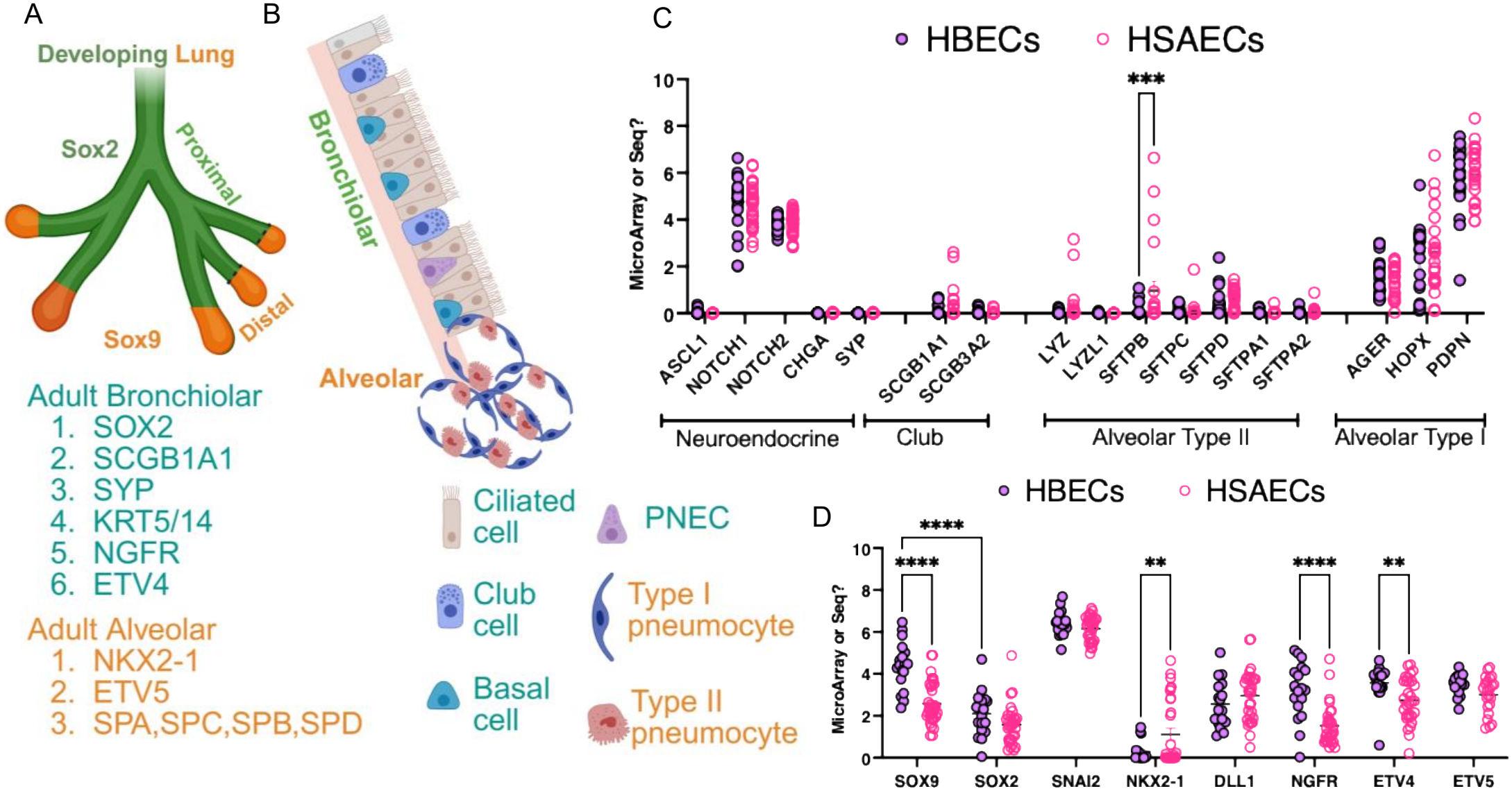
SOX9 is among the stem/developmental factors expressed in human basal cells. A) Schematic of the developing mouse lung depicting Sox2 and Sox9 localization. B) Schematic of adult human lung epithelium, with genes that demarcate the bronchiolar and alveolar regions. C and D) RNA-sequencing of patient lung biopsies from the bronchi/bronchioles of 18 human bronchial epithelial cell (HBEC) lines and 30 human small airway epithelium cell (HSAEC) that exist at the bronchoalveolar duct junction (BADJ). Each dot represents a single patient. C) RNA expression of known markers of distinct cell types found in the adult mouse and human lung. D) RNA expression of basal and stem/progenitor genes in adult lung. Statistical significance achieved by Mixed-model two-way ANOVA, P**<0.007, P***=0.0002, P****<0.0001

The intermediate filament heterodimers KRT5/KRT14, act as functional markers of pulmonary stem/progenitor (basal cells) in the mouse trachea and throughout the human bronchiolar epithelium (Hong et al. 2004; Rock et al. 2009). We validated the expression of the DEG that made up the epithelial/basal stem cell signature by immunofluorescence in the lung cell line pair and further investigated whether the differences were also detected in other epithelial cells (Fig. 3). KRT5/14 proteins together with the somatic stem cell marker, CD133, (Kania et al. 2005) became significantly upregulated at the wounded edge of the normal cells, although we did not observe increased CD133 RNA (Fig. 3A, 3B and Supplemental Fig. 3A-3C). While cytokeratin expression has been shown to be upregulated in squamous carcinomas of the lung (LUSC) and other carcinomas derived from basal cells (Bass et al. 2009; Ferone et al. 2016), in the HCC4017 cancer cells (previously defined as an Adenocarcinoma with Large Cell characteristics (Gao et al. 2017)) we did not observe increased RNA or protein expression either at or after wound induction (Fig. 3B and Supplemental Fig. 3C). Examination of transcription (Txn) factors canonically associated with EMP, and basal stem cell identity revealed several interesting observations. We found the RNAs of several of the EMP Txn factors: 1) such as SOX9, SLUG and TWIST were significantly upregulated in the normal cells from no scratch (NS) to wound closure (T=24) but not the cancer cell line, 2) genes such as TWIST and SLUG were more highly expressed in the normal primary cells than the cancer cells throughout migration, 3) while other established Txn factors such as SNAIL and ZEB1/2 were expectedly higher in the cancer cells than the normal cells (Fig. 3C). Given these results we next validated the protein expression of KRT5 and SOX9 in several of the other epithelial cell lines (Fig. 3D-3F). In the HBEC3KT cells, another normal lung epithelial cell line, we found low expression of SOX9 and KRT5 in the NS condition. Subsequently, we observed upregulated protein expression of both SOX9 and KRT5 at T=0 only at the wounded edge, like what we observed in the HBEC30KT cells (Fig. 3A, 3D and Supplemental Fig. 3B). The normal mammary epithelial cell line MCF10A had clusters of cells that were SOX9+, but at wound induction only KRT5 was expressed. However, cells migrating into the wound later upregulated both SOX9 and KRT5 (Fig. 3E). The normal pancreatic cells HPDE also had a few individual cells with high expression of SOX9, interestingly KRT5 was upregulated at T=0, but decreased at wound closure (Fig. 3F). Like the lung carcinoma cells, PANC1 cells did not have expression of KRT5 at any point during the pre- or post-migratory process (Fig. 3G). We also investigated two skin keratinocyte cell lines, one non-malignant cell line, the TERT-induced immortalized human skin keratinocytes (hTERT K) and HaCAT (demonstrated previously to form tumors in immunosuppressed mice (Sauter et al. 1999)). hTERT K cells like the normal lung cells upregulated both SOX9 and KRT5 at T=0, as did the HaCAT cells grown in the high nutrient media R5 (Fig. 3H and 3I). Intriguingly, HaCAT cells grown in the low nutrient normal cell media, K2 (as previously described), upregulated SOX9 before wounding, but not KRT5 (Fig. 3I). In summary, we found upregulation of KRT5 at the onset and throughout migration was not specific to HBECs (with high basal cell signatures), but also other non-malignant cell lines isolated from skin, mammary and pancreas. Furthermore, SOX9 expression was also present at wound induction and throughout migration in all the cells we examined. SOX9 and other txn factors such as TWIST have been classically associated with EMP of the premetastatic niche of primary tumors. However, our findings suggest normal cells from a variety of tissues also engage EMP during wound-healing and migration. Given its recognized roles during developmental and oncogenic EMP (Lin et al. 2016; Malladi et al. 2016; Domenici et al. 2019; Ma et al. 2020), we decided to dig deeper into the functions of SOX9 during premigratory and migratory stages of normal and cancer cells.

**Figure 3.**
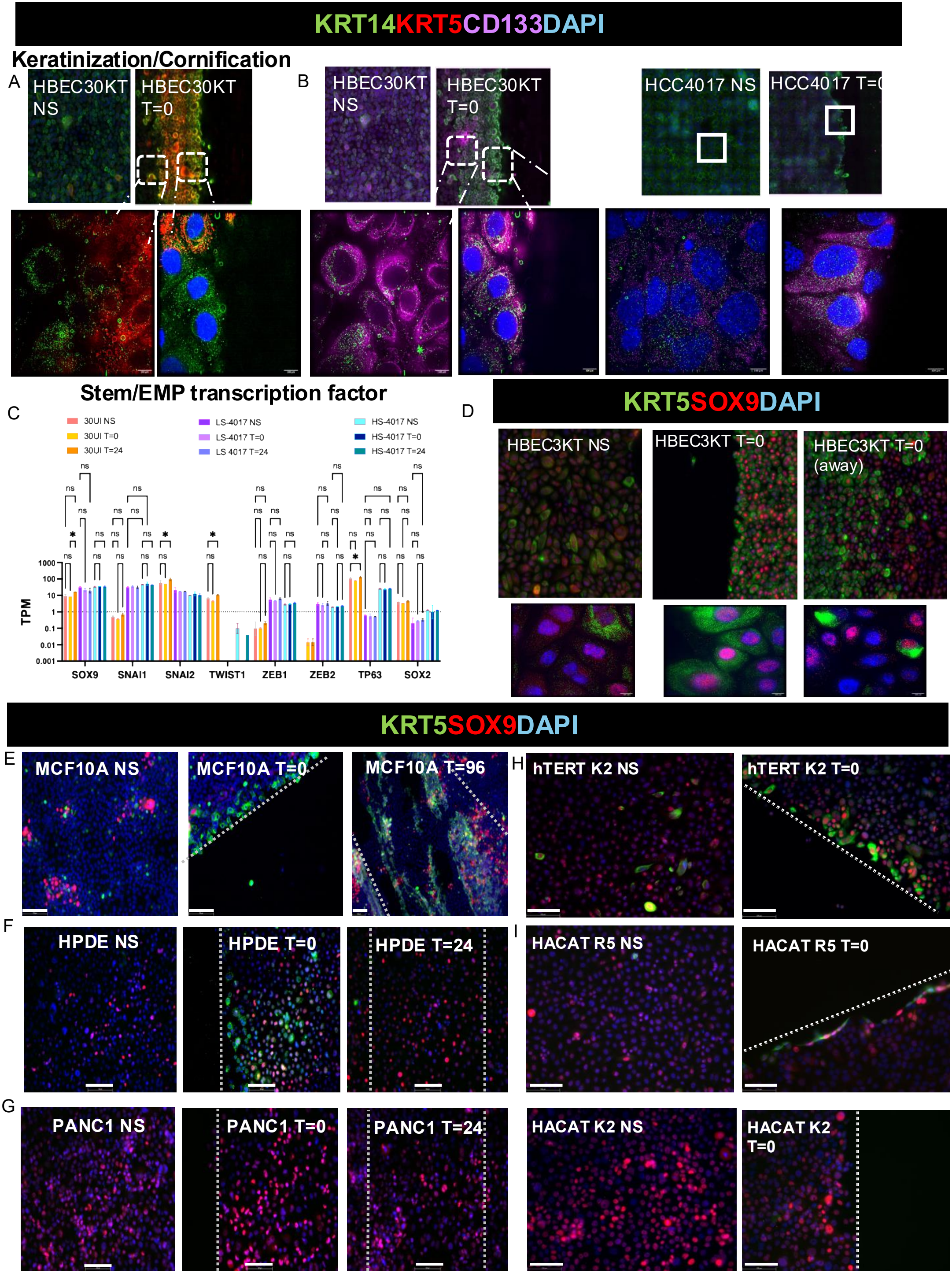
Stem/Developmental factors differentially change in normal compared to cancer cells. Top Panel) Tiled snap-shot images of paraformaldehyde (PFA)-fixed HBEC30KT and HCC4017 cells at confluency (no scratch, NS) and wound induced (T=0) A) HBEC30KT cells stained for KRT14 and KRT5. B) HBEC30KT and HCC4017 cells stained for CD133 and KRT14. Boxed images in **A and B)** taken at high resolution and magnification (60X). Images were deconvolved using SoftWoRx tools for OMX imager. Z-projection analysis of images were created by applying MAX INTENSITY projection methods to compile all pixels within the Z-stack. C) RNA expression from RNA-seq of several of the genes that make up EMP and stem/progenitor signatures. Statistical significance achieved by two-way ANOVA of individual experiments N=2 SOX9 T0-T24 *P= 0.0249; TWIST1 T0-T24 *P=0.0211; Slug T0-T24 *P=0.0211; TP63 T0-T24 *P=0.0211. D)Tiled snap-shot images of PFA-fixed HBEC3KT cells at confluency (no scratch, NS) at and away from the wound at induction (T=0) stained for KRT5 and SOX9. Images were taken on OMX imager and processed as described in **A and B**) Scale bars = 100 µm. Images of PFA-fixed cells E) normal mammary (MCF10A), F) normal pancreatic ductal epithelial (HPDE), and G) pancreatic cancer (PANC1) H) TERT-induced immortalized human skin keratinocytes (hTERT K) and I) HaCAT under normal growth conditions (R5) or adapted to K2 were stained for KRT5 and SOX9 under NS and T=0 conditions. Scale bars = 100 µm. Images in (E-I) were taken on Leica DMC 4500 microscope and analyzed using Leica Application Suite software.

### Differences in SOX9 and SOX2 expression throughout migration in normal and cancer cells

The lung endoderm becomes spatiotemporally and functionally patterned via the actions of the SOX proteins–SOX2, which controls the differentiation of the bronchiolar conducting airways of the proximal lung, and SOX9 which regulates the differentiation of the alveolar gas exchange regions of the distal lung (Chang et al. 2013; Rockich et al. 2013; Danopoulos et al. 2018). Recently, epigenetic switching between SOX2 (shown to regulate cancer cell proliferation), and SOX9 (shown to promote cancer cell invasion) has been proposed as a mechanism for aggressive tumorigenesis (Lin et al. 2016; Malladi et al. 2016; Domenici et al. 2019). Thus, we investigated whether these previous observations of SOX2-SOX9 transitions were also true throughout cancer and normal cell migration.

First, we examined the spaciotemporal changes in H9 human embryonic stem cells (hESCs) known to express high levels of SOX2. Ectopic Sox9 has previously been shown to suppress Sox2 expression, promoting ESC differentiation and germ cell layer formation via upregulation of p21(WAF/CIP1)(Yamamizu et al. 2014). We observed at confluence in the H9 cells, SOX2 was expectedly high while there was no expression of SOX9. However, upon wound initiation SOX9 expression was induced at the wounded edge, and SOX2 expression became reduced (Supplemental Fig. 3D). We further examined the expression dynamics between SOX2 and SOX9 in several normal tissues: from lung, (HBEC3KT, Fig. 4A), pancreas (HPDE, Supplemental Fig. 3E), kidney (HK2, Supplemental Fig. 3F) and cancer cells from lung (HCC2352, Fig. 4B; HCC1313, Supplemental Fig. 2G) and breast (HCC1954 PA and HCC1954 LCC, Supplemental Fig. 3H-3I). SOX9 expression mirrored what previously observed with KRT5, low prior to wounding, increased at the wounded edge at T=0, in several of the cell lines we examined (Fig. 4A-4B; and Supplemental Fig. 3D-3I). Interestingly, the LUSC–HCC2352 cells had moderate expression of SOX9 prior to wounding that remained high in the ‘leader’ cells migrating into the wound from T=18 to T=24 hours (Fig. 4B). In HCC1954 parental and the latent brain metastatic cells we observed expression of SOX9 in unwounded cells. At T=0, in the parental cells SOX9 expression was localized to the wounded edge, but decreased as migration concluded, where the latent metastatic cells maintained SOX9 expression at all time points examined (Supplemental Fig. 3H). SOX2 expression was also high in both unwounded parental and latent metastatic cells. However, in the parental cells SOX2 decreased at T=0 and returned as migration slowed, whereas in the latent cells, SOX2 expression was lost at wound induction and throughout migration (Supplemental Fig. 3I).

**Fig. 4.**
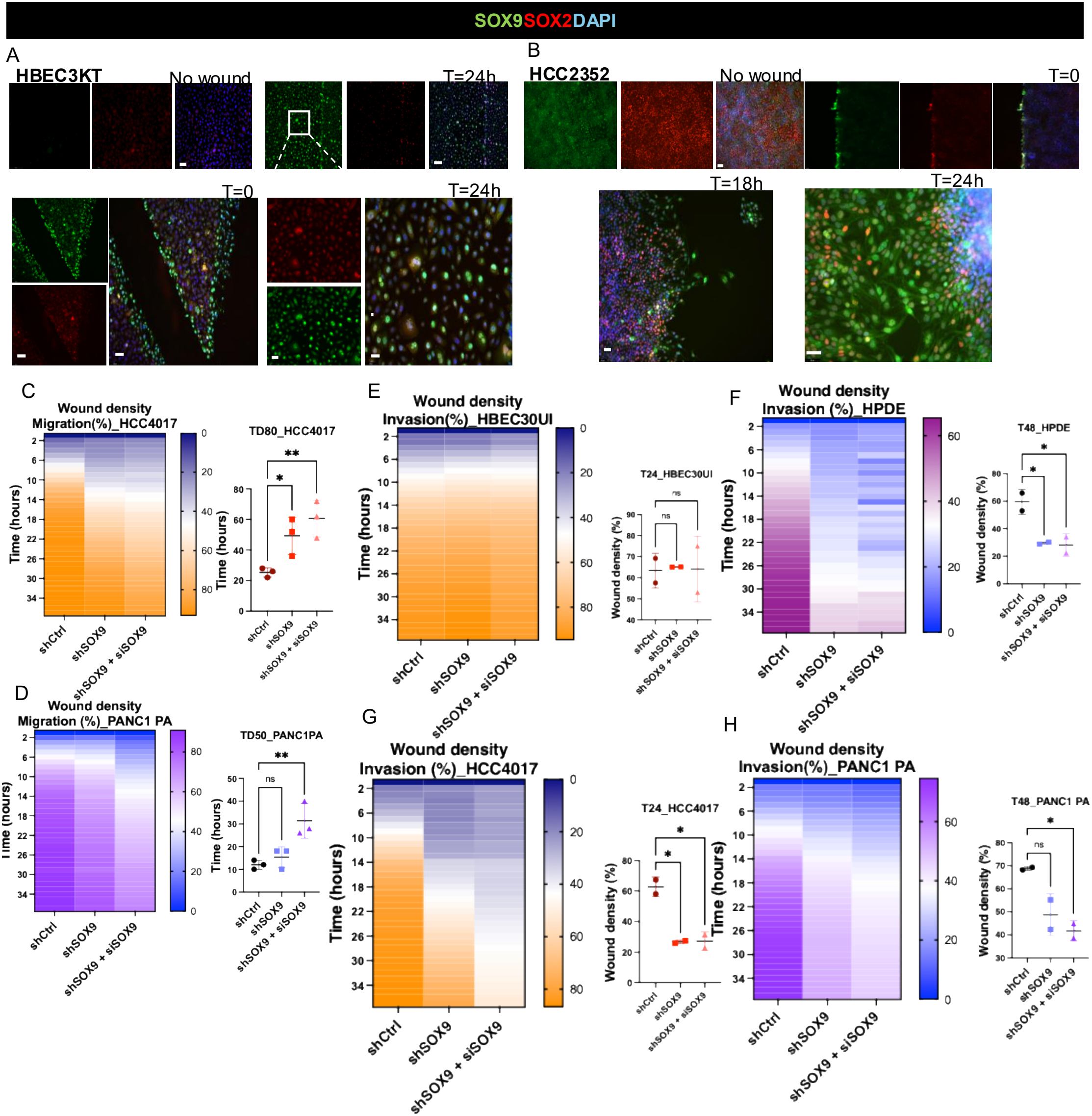
Loss of SOX9 leads to decreased invasion in the normal pancreatic cells, lung and pancreatic cancer cells and but not the normal HBEC cells. Images of PFA-fixed cells: A) HBEC3KT and B) HCC2352 carcinoma cells under conditions NS (no wounded), T=0 (wound induced), T=18 hours (during migration) and T=24 hours (wound closure) stained for SOX9 and SOX2. All images were taken on Leica DMC 4500 microscope and analyzed using Leica Application Suite software. Scale bars = 100 µm. Heatmaps (Left) depict the migration rate of C) HCC4017 and D) PANC1; dot plots (Right) represent the quantification of the time for wound of normal and cancer cells to reach 80%. Statistical significance achieved by one-way ANOVA of individual experiments N=3 where each dot represents a single experiment of combined replicates within a 48-hour period. Heatmaps (Left) depict the invasion rate of E) HBEC30UI and F) HPDE, G) HCC4017 H) PANC1 through Matrigel; dot plots (Right) represent the quantification of wound density at time, T=24 time for E) HBEC30UI and F) HPDE and T=48 for G) HCC4017 and H) PANC1. Statistical significance achieved by one-way ANOVA of individual experiments N=2 within a 48-hour period. For Migration: HBEC30UI ns>0.999; HCC4017 *P=0.0465 **P=0.0091; HPDE *P=0.039 **P=0.0029; PANC1 ns=0.67 **=0.0073. For Invasion: HBEC30UI, ns>0.900; HPDE *P<0.04; HCC4017 *P<0.011; PANC1 ns=0.0683 *P=0.0315.

Sox2 expression has also been shown to be required for branching morphogenesis, and its overexpression during lung development leads to increased differentiation of neuroendocrine and pre-basal cells (Gontan et al. 2008). Consequently, SOX2 has also been shown to act as a lineage-specific oncogene for small cell lung cancer (SCLC) and LUSC (Bass et al. 2009; Rudin et al. 2012; Boumahdi et al. 2014; Ferone et al. 2016). We observed SOX2 expression was low in HBEC3KT (Fig. 4A) or not expressed at all in the HCC1313 (a LUSC cell line) (Supplemental Fig. 3G). HPDE had some expression at confluency and rearranged expression at T=0 (Fig. 3F; Supplemental Fig. 3E). Interestingly at wound closure, SOX2 expression together with SOX9 were increased in the HBEC3KT cells (Fig. 4A). SOX2 expression was high in several colonies of the HK2 kidney cells, before wounding but loss upon wound induction (Supplemental Fig. 3F). SOX2 expression in the other LUSC cells, HCC2352 was high before wounding, became rearranged solely to the wound and increased expression in the ‘follower’ cells behind the ‘leader’ cells at the wounded edge (Fig. 4B). In summary thus far, we were able to recapitulate the expression switching between SOX2-SOX9 in at least one LUSC cell line, HCC2352 and the previously described HCC1954 parental cells (Malladi et al. 2016), however we did not observe these phenomena in vitro in the other LUSC cell line HCC1313 or the latent HCC1954 cells. This could be a result of several factors, including the chemotherapy regimen of the patients where the cells were isolated, as EMP has recently been shown to be important for chemoresistance but not metastasis (Fischer et al. 2015; Zheng et al. 2015). Interestingly, we additionally observed dynamic expression of SOX2 and SOX9 in several of the normal cells examined, indicating that the expression switching between SOX2-SOX9 is not solely a tumorigenic phenomenon.

### Loss of SOX9 leads to decreased invasion in the normal pancreatic cells, lung and pancreatic cancer cells and but not the normal HBEC cells

Since we observed SOX9 marked the leader cells at the wounded edge in normal and cancer cells, we investigated whether its expression was required for migration and/or invasion. We used the SX5 Incucyte live-cell imager, which we previously employed to develop the unbiased high-throughput screen identifying cell lines with high migration and invasion potential described in our previous manuscripts (Kim et al. 2023; Kim et al. 2026) (Supplemental Fig. 4A). We used two experimental set-ups, first we made stable cell lines expressing a shSOX9 construct, however, to achieve full knockdown we added siSOX9 (Supplemental Fig. 4B). SOX9 loss did not significantly impact 2D migration on collagen in the normal lung or pancreatic cells (Supplemental Fig. 4C and 4D). However, knockdown of SOX9 in the lung and pancreatic carcinomas did result in a significant decrease in 2D migration on collagen. Next, we examined the invasion potential of all four cells lines, in Matrigel. While a migration is a major component of invasion, additional genes are required to move through extracellular matrices, such as the matrix metalloprotease, MMP9. While we observed MMP9 was increased under low nutrient conditions during migration (Supplemental Fig. 4E), recent evidence reveals that MMPs are not necessary for basement membrane invasion (Kelley et al. 2019). Loss of SOX9 in the normal lung cells did not influence their invasive capabilities (Fig. 4E), but significantly impaired the ability of the normal pancreatic cells to invade Matrigel (Fig. 4F). Finally, we found that loss of SOX9 in both lung and pancreatic carcinomas significantly impaired their ability to invade Matrigel (Fig. 4G and 4H). Taken together we discovered both non-malignant and malignant pancreatic cells required SOX9 expression to invade extracellular matrix, as did the lung carcinoma cells, but the normal HBECs with a high basal cell-like signature did not.

Although the HBEC30UI cells are not immortalized and we do not passage these cells for more than 2-3 weeks in culture, we next examined how loss of either Sox2 or Sox9 in freshly isolated primary mouse tracheal basal cells would regulate their ability to migrate and initiate differentiation. Using a modified tracheosphere assay previously described (You and Brody 2013), we developed spheroids from conditional Sox2 and Sox9 knockout animals. Spheres isolated from both Sox2 and Sox9 animals form with the same efficiency prior to mCherry-Cre recombinase viral induction (Fig. 5A). Infection with Cre virus ex vivo followed by the initiation of differentiation with retinoic acid led to differentiation in the Sox2 knockout spheres, measured by the migration of cells from the spheres on 2D Matrigel (Fig. 5B). Intriguingly, we observed knockout of Sox9 in tracheospheres did not allow for differentiation-induced migration (Fig. 5C-5D) of the lung basal cells in five of the six spheres treated (Supplemental 5B) but did allow for continued growth (Fig. 5C and Supplemental 5B). Here, we identified a previously underappreciated role for Sox9 in basal cell differentiation and migration.

**Fig. 5.**
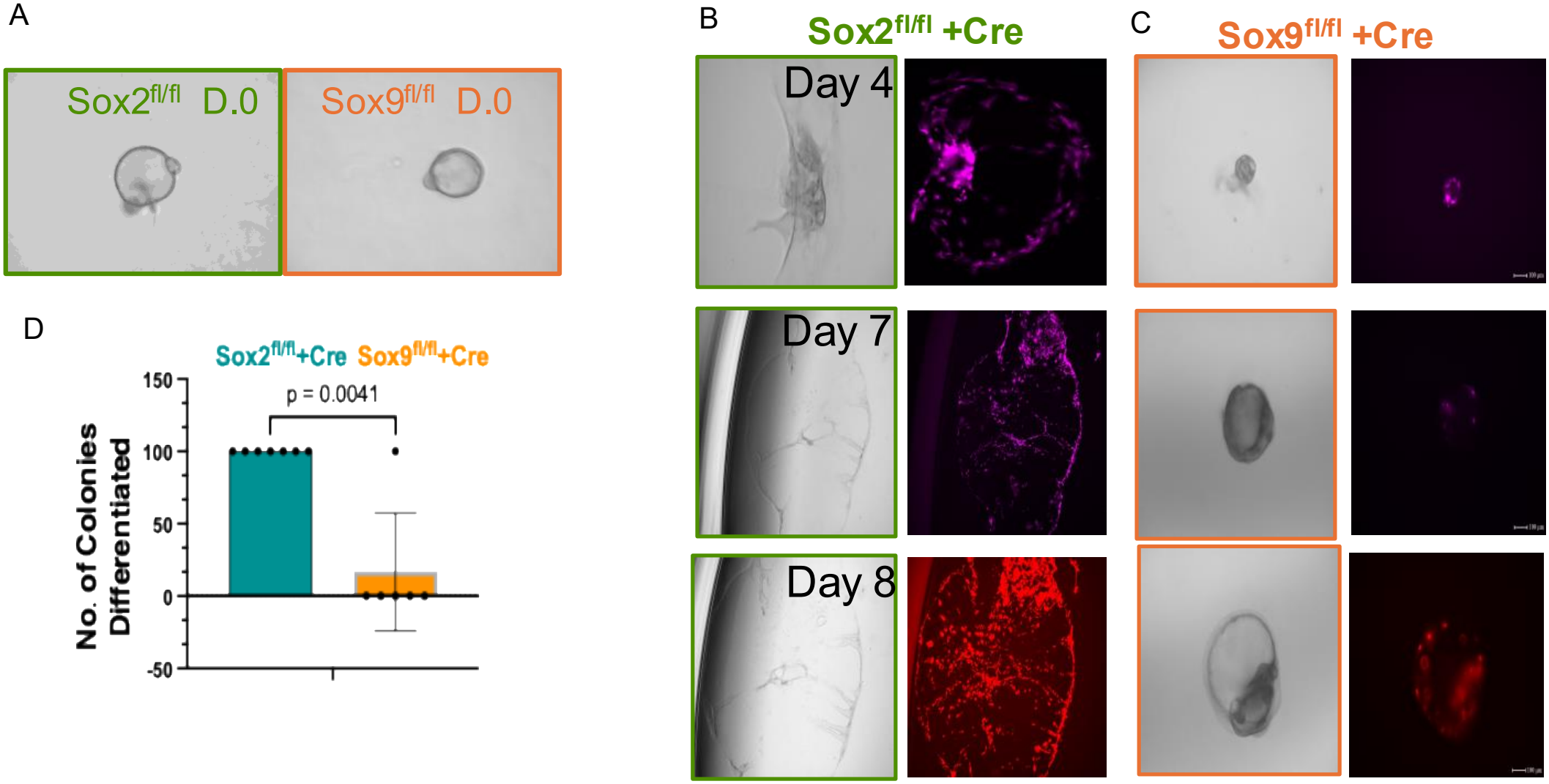
Sox9 loss prevents epithelial cell differentiation-driven migration. Tracheospheres were isolated from conditional Sox2 and Sox9 floxed mice and grown 3D ex vivo in Matrigel. Spheres were removed from Matrigel and plated 2D on Matrigel with retinoic acid to induce differentiation and migration. A) Representative spheres that formed from pre-adenoviral induction. B) Sox2 and C) Sox9 floxed spheres infected with adenoviral Cre. D) Quantification of spheres that initiated differentiation-driven migration. Statistical significance achieved by Welch’s t-test n=3 for Sox9^fl/fl^ animals and n=2 for Sox2^fl/fl^ animals. Each dot represents a well in a 12-well dish.

### Heterozygous loss of Sox9 prevents KRAS-driven lung tumor but not stomach tumors

KRAS mutations are classically associated with adenocarcinomas and not squamous cell carcinomas (Winslow et al. 2011; Karachaliou et al. 2013; Haigis 2017; Mathey-Andrews et al. 2026). SOX9 has been shown to act downstream of KRAS signaling in the lung, both developmentally and during tumorigenesis (Chang et al. 2013; Zhong et al. 2023). SOX2 amplifications are observed most frequently in LUSC and SCLC (Maier et al. 2011; Rudin et al. 2012; Boumahdi et al. 2014). Given these previous observations, we decided to investigate whether expression of mutant KRAS in Sox2+ cells in the adult mouse would induce tumors that were more adenocarcinoma-like or squamous cell carcinoma-like and whether we could push metastatic tumors with low doses of tamoxifen over time. We were able to recapitulate that induction of mutant KRAS in club cells (which also reside in Sox2+ bronchiolar regions) gave rise to adenocarcinomas in 100% of our activated mutant KRAS^G12D^ mice (Table 1) (Cho et al. 2011). Intriguingly, induction of KRAS^G12D^ using a SOX2CreER model gave rise to lung adenocarcinomas (in 7/8 mice) and stomach squamous cell carcinomas (in 8/8 mice) while SOX2creER+ wild type littermates had macrophage aggregates in only one of the three mice treated indicative of damage followed by repair (Table and Fig. 6A). Lung tumors in the KRAS^G12D^ model were found in the bronchi, bronchioles and lung periphery (Fig 6). Next, we investigated whether loss of Sox9 would slow tumor progression. Indeed, heterozygous loss of Sox9 in the Sox2-driven KRAS cells did not support lung tumor formation but did continue to sustain aggressive formation of stomach squamous cell carcinoma (Table 1 and Fig. 6B). Loss of Sox9 together with KRAS presented with multifocal regions of hyperplasia in three of the five mice, but not adenocarcinomas (Fig. 6C).

**Fig. 6.**
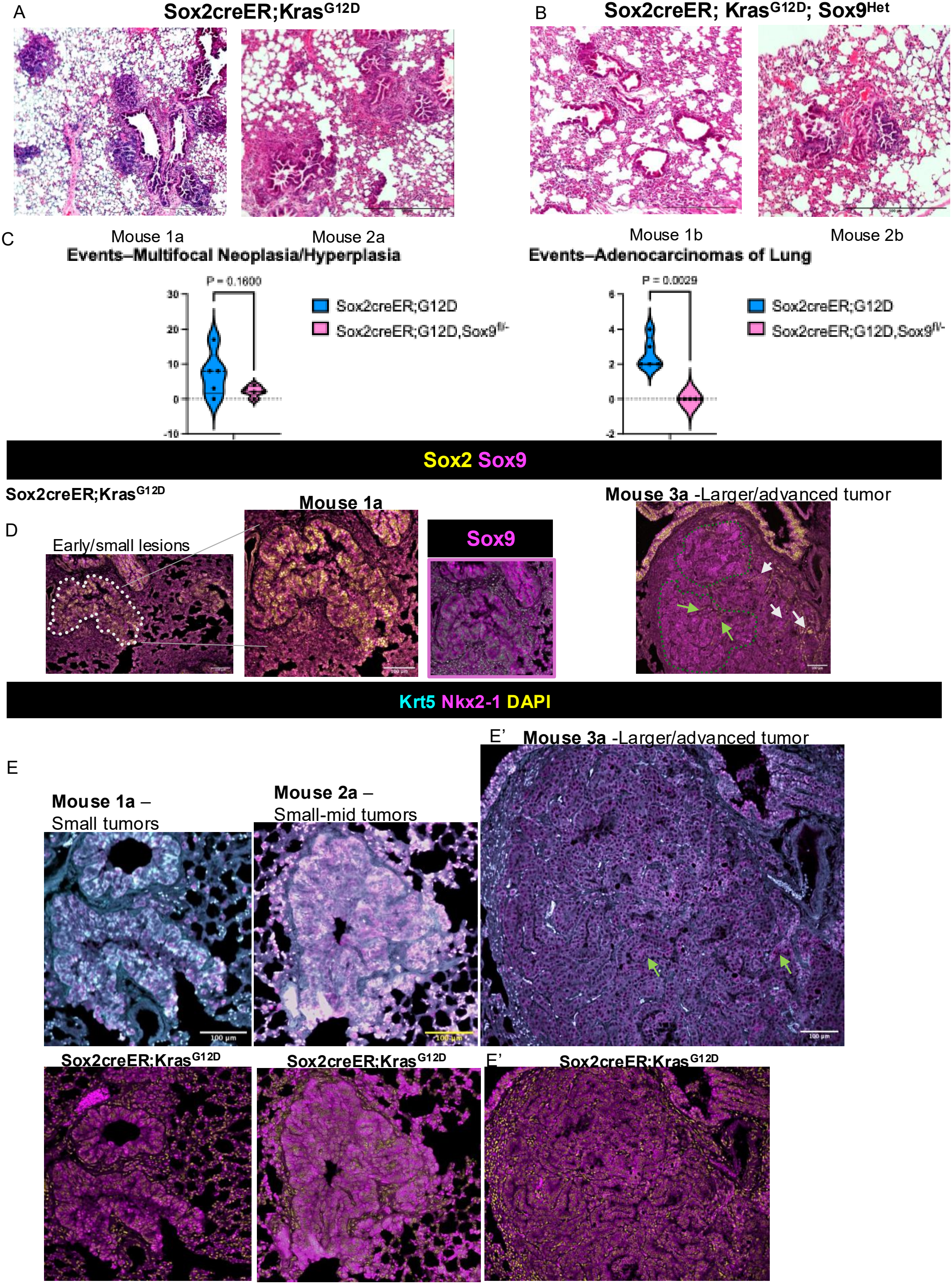
Heterozygous Sox9 loss prevents Kras-driven tumor formation. H&E staining was done for the lung tumor tissues derived from A) Sox2CreER,KRAS^G12D^ and B) Sox2CreER,KRAS^G12D^; Sox9^+/−^. Graphs quantifying hyperplasia/neoplasia and adenocarcinomas in mice from experiment in A) and B) Statistical significance achieved by Welch’s t-test. Sox2CreER,KRAS^G12D^ n=5 mice Sox2CreER,KRAS^G12D^; Sox9^+/−^ n=5. IHC-IF of serial sections for D) Sox2, Sox9 and E) Krt5 and Nkx2-1 in three of the Sox2CreER,KRAS^G12D^ mice, E’) Staining of the larger tumor.

**Table 1.** Timeline and pathology of KRAS driven tumors.

| **Model (Genes)** | **Cells of Origin** | **Pathology** | **Efficiency** | **Time** |
|---|---|---|---|---|
| **CCSPcreER;G12D** | Club cells | Adenocarcinoma | 6/6 (100%) | <3 mo. |
| **CCSPcre ER;G12D; Sox9 Heterozygous Expression** | Club cells | Adenocarcinoma | 2/2 (100%) | ~3 mo. |
| **Sox2creER;G12D** | Stem cell compartments of lung, digestive system, brain | Multi-focal adenocarcinoma of lung; squamous carcinoma of stomach | 2 Cohorts- 8/8(100%) had stomach tumors; 7/8 (87%)had lung tumors | ~2 mo. |
| **Sox2creER;G12D; Sox9 Heterozygous Expression** | Same as above | Small glandular neoplasia of lung, no lung adenocarcinomas; Squamous carcinoma of stomach | 5/5 (100%) had stomach tumors 3/5 (60%)had hyperplastic abnormalities lung, 2/5 (40%)had normal lung | ~2 mo. |
| **Sox2creER alone** | Same as above | Multi-focal macrophage aggregates in lung indicative of damage/repair | 1/3 (33%) | ~2 mo. |

We observed that several of the KRAS^G12D^ mice had early adenocarcinoma lesions while others had more aggressive tumor formation (Fig. 6D-E). Sox2, unlike Sox9 maintains its expression in the normal mouse lung into adulthood specifically in the bronchiolar regions (Fig. 6D). Next, we examined the expression of Sox2 and Sox9 in early and late adenocarcinoma lesions. In the more aggressive tumor, we observed loss of Sox2, except for specific regions at the periphery of the tumors denoted with white arrows (Fig. 6D). In both mice with the adenocarcinomas, we observed nuclear localization of Sox9 (Fig. 6D). Finally, we examined expression of the basal/squamous cell marker, Krt5 and the adult alveolar marker, Nkx2-1. Krt5 (cytoplasmic) and Nkx2-1(nuclear) expression was high in smaller tumors closer to bronchiolar regions (Fig. 6E). While Krt5 expression significantly decreased in the larger tumor, Nkx2-1 was still moderately expressed (Fig. 6E’). In summary, we found that Sox2-driven mutant KRAS bearing tumors 1) had high Sox2 and Sox9 expression and 2) highly expressed both basal/squamous (Krt5) and alveolar markers (Nkx2-1) in smaller tumor lesions but waned in the larger tumors. These data open further avenues of inquiry into how tumor modeling in mice could better exhibit human cancer heterogeneity and tumor evolution within other NSCLC subtypes.

## Discussion

While the lung comparatively has increased regenerative capacity, compared to other organs like the heart or brain, lung diseases remain one of the leading causes of death world-wide (Kotton and Morrisey 2014; Labaki and Han 2020; Soriano et al. 2020; Croasdell Lucchini et al. 2021). Injury-regeneration studies ranging from lamprey to humans indicate intermediate filaments act as major contributors of the healing process (Jin et al. 2005; Cheng et al. 2016; Velez-delValle et al. 2016; Peuhu et al. 2017; Duarte et al. 2019). We found that intermediate filament proteins such as Vimentin and KRT5/14, were upregulated at the onset of wounding in normal cells from lung, skin, pancreas and mammary gland. However, while primary lung and pancreatic and cancer cell lines (HCC4017 and PANC1 parental) classically expressed Vimentin before wound induction and during migration, we also observed other cancer cell lines that did not such as the liver metastatic clone of PANC1 and the lung cancer cell line pair H2085 and H2086. This raises the question of whether there are other intermediate filament proteins that may be important to metastasis that have not been characterized.

Post-gastrulation expression of Sox9 at the distal tips is key to branching morphogenesis of the lung, pancreas, endothelial cells, and mammary glands (Seymour et al. 2007; Reginensi et al. 2011; Guo et al. 2012; Chang et al. 2013; Rockich et al. 2013; Kumar et al. 2015; Danopoulos et al. 2018; Zhao et al. 2021; Ievlev et al. 2022). Currently we find that SOX9, which was previously thought to be solely expressed in the embryonic lung distal tips, which post-differentiation gives rise to alveolar type I and type II cells, is also upregulated in human basal cells and key to migration and invasion of other non-malignant cells and pancreatic and lung carcinomas. The early lung progenitors of each epithelial compartment in the mouse are marked by Sox2+ cells in the developing proximal lung (which gives rise to all bronchiolar lineages) and Sox9+ cells at the multipotent distal tips (which gives rise to the alveolar lineages). Here, we additionally observed that switching between expression of SOX2-SOX9 occurred in hESC and non-malignant cells indicating this is not a tumorigenic phenomenon. These data also raise questions of what are the downstream targets of both SOX2 and SOX9 during these processes in normal compared to cancer cells throughout migration.

We have recently found Sox9 participates RNA-directed feedforward loops with the RNA-binding proteins, Lin28A and Lin28B. We recently published that human SOX9 activates the regulatory elements of human LIN28A/LIN28B (Thevarajan et al. 2025), while formerly discovering the Lin28 proteins, binds and enhances stability of *Sox9* mRNA leading to increased protein expression during lung branching morphogenesis (Osborne et al. 2021). Thus, it would be interesting to examine whether these RNA-directed feedforward loops with LIN28 are key to the role of SOX9 during cancer stem cell formation or metastasis, especially given the recent roles for LIN28B in neuroblastoma metastasis(Missios et al. 2021). SOX9 is also downstream effector of oncogenic and developmental KRAS (Chang et al. 2013; Zhong et al. 2023) and participates in the transition from proliferative states governed by SOX2 to metastatic states that itself regulates in aggressive carcinomas (Lapierre et al. 2016; Lin et al. 2016; Malladi et al. 2016; Domenici et al. 2019; Balachandran and Narendran 2023). Thus, it would be compelling to further compare the SOX9-driven developmental and tumorigenic programs in lung and other organs such as pancreas.

## Materials and Methods

### Animal Experiments and Genetically Engineered Mouse Models

All animal-related experiments and procedures were performed with the Guide for Care and Use of Laboratory Animals approved by the Institutional Animal Care and Use Committee (IACUC) at UTSW. The Sox2-creER (017593), Sox9 conditional KO mice (013106), Sox2 conditional KO (013093), Kras G12D (008179) were purchased from The Jackson Laboratory. Tamoxifen (Sigma Aldrich, 579000) was diluted in corn oil to 10-20 mg/ml and administered intraperitoneally at a dose of 0.075 mg/g per mouse weight in grams and at twice one week apart. Wildtype littermate controls (without expression of Cre recombinase or with Cre alone) were used for all experiments.

### Adult mouse tracheal ex vivo culture

Adult tracheal basal stem cell were isolated and cultured as described in (You and Brody 2013), with the following modifications: Conditional Sox2 and Sox9 adult mice (three/genotype) were anesthetized with ketamine. Tracheas were removed and dissociated in collagenase/dispase with DNAse I. Cells were counted and plated 100,000 cells per well. Cells were grown in 3D (for sphere formation) and on 2D (for submerged differentiation induction) Matrigel (Corning, 356231)/mTEC (mouse tracheal epithelial cell media). mTEC media basic media composition: DMEM/F12 (Gibco, 12491-015 and 21121-022), HEPES (15mM, Sigma H3375), Glutamine (4mM), NaHCO3 (3.6mM), 1x Pen/Strep (Corning, 3000CI). mTEC plus media 250mL of basic media+ insulin/transferrin/selenium (Gibco, 41400-045), Cholera Toxin, EGF, BPE (Gibco, 13028-014), FBS. Once tracheospheres formed cells were removed from Matrigel (via digestion with TrypLE) and infected with adenoviral Cre recombinase as spheres. Induction of differentiation was induced with retinoic acid. Passaging of spheres post-infection was carried out a minimum of twice.

### RNA-Sequencing and Cell treatments

RNA-sequencing of the cell lines HBEC30 (in their growth media, KSFM) and HCC4017 in their growth media, RPMI+5% FBS (R5). Cancer cells were also adapted to KSFM+2% FBS, (K2) for three days prior. RNA was extracted in Trizol from cells: at confluence (NS), wound induction (T0), and 24-hour post wound induction as cell migrated in the wound (T24). RNA Data from RNA-sequencing (Raw Sequence Reads) has been deposited in the NCBI/NLM Sequence Read Archive (SRA) under the accession PRJNA1262509.

### Cell lines and treatment

Lung cancer cells (unless otherwise noted) and human bronchial epithelial cells (HBECs), un-immortalized and immortalized, were derived and maintained by the Minna lab in Hamon Cancer Center, UTSW Dallas, TX (Ramirez et al. 2004; Sato et al. 2013; Gao et al. 2017). The immortalized human pancreatic ductal epithelial (HPDE H6c7) cell line was purchased from Kerafast (EAC001-FP). Human proximal epithelial kidney cells HK2, were purchased from ATCC (CRL-2190). Human embryonic stem cell line H9 was prepared by Dr. Sushama Sivakumar (UT Southwestern Medical Center, Dallas, TX). Human mammary epithelial cell line MCF10A were obtained from Dr. Elisabeth Martinez laboratory in Hamon Cancer Center, UT Southwestern Medical Center, Dallas, TX. Human pancreatic cancer cell lines PANC1 and C5LM2 were cell lines obtained from derived and derived from liver metastases of a PANC1 tumor-bearing mouse generated by the Brekken lab (UTSW, Dallas, TX) (Ostapoff et al. 2014). Human breast cancer cells, HCC1954 Parental and the, LCC2 – isolated from brain-metastases– were obtained from the Malladi lab (UTSW, Dallas, TX)(Malladi et al. 2016). Human keratinocyte cell lines HaCaT and hTERT-expressing human keratinocytes were obtained from the Harris-Tryon lab (UTSW Dallas, TX). All lung, breast, pancreas, skin cancer cell lines and A375 were cultured in RPMI Sigma Aldrich, R8758) with 11mM glucose and 2mM glutamine supplemented 5% FBS (26140-079, Gibco / 35-015-CV, Corning). Human bronchial epithelial cell lines, HPDE H6c7, HK2 and hTERT Keratinocytes were maintained in keratinocyte-SFM (KSFM) media supplemented with Bovine Pituitary Extract (BPE) and human recombinant Epidermal Growth Factor (rEGF) per manufacturer’s instruction (Cat. No. 17005042, Thermo Fisher Scientific). MCF10A was cultured in MEGM^TM^ Mammary Cell Growth media per manufacturer’s instruction (CC-3150, Lonza). Human cell lines were authenticated to confirm origin, and all cell lines were pre-treated with Plasmocin (ant-mpt-1, InvivoGen) and all cell lines were confirmed to be free of mycoplasma (Myco-Sniff-Rapid^TM^ Mycoplasma Luciferase Detection Kits, 3050402, MP Biomedicals) before use.

### Culture and immortalization of HBECs and HSAECs

Lung tissues were obtained from donors with informed consent under a protocol (Minna Lab) approved by the Institute Review Board at UT Southwestern Medical Center. The method used for the immortalization of HSAECs was similar to the protocol for immortalizing HBECs as described previously with the main difference being the use of different defined media, SAGM (Lonza, Walkersville, MD) for HSAECs, K-SFM (Invitrogen, Carlsbad, CA) for HBECs, and use of normoxia (Ramirez et al. 2004).

### Adaptation of cancer cells to Keratinocyte-SFM

Cancer cells were all adapted for 8-10 passages until they repeatedly were able to exponentially growth with > 90% cell viability in RPMI with 11 mM glucose and 2 mM glutamine supplemented with 5% FBS. Further short-term (3 days) and long-term (2 weeks) adaptation of cancer and normal cells were done in KSFM alone or with 2% FBS.

### Immunofluorescence staining

About ∼40,000 cells were grown on 35mm glass-bottom cover dishes (P35G-1.5-14-C, MatTek) first coated with bovine collagen solution (125-50, CELL APPLICATINS INC) for 1 hour. Wound inductions at T=0 were made using pipette-suction method. Cells were rinsed in PBS twice and fixed with 4% paraformaldehyde diluted in PBS pH 7.4 for 1 hour at room temperature. Cells were permeabilized with 0.5% Triton X-100 in PBS for 5 minutes and incubated in blocking solution (5% Donkey serum and 0.5% Triton X-100 in PBS) for 30 minutes at room temperature. Cells were incubated with the following primary antibodies at concentrations of 1:500 or 1:250 diluted in blocking solution: (KRT5: Cytokeratin 5 (G-2) mouse monoclonal antibody, Santa Cruz Biotechnology Inc, Cat#377431), (KRT14 rabbit polyclonal antibody, Invitrogen, Cat#PA5-99310), (CD133 (prominin-1) rat monoclonal antibody (13A4), Invitrogen, Cat#14-1331-82), Anti-E-cadherin purified mouse antibody, BD Biosciences, Cat#610182), Vimentin (D21H3) XP Rabbit monoclonal antibody, Cell signaling, Cat#5741), Alpha tubulin rabbit polyclonal antibody, Abcam, Cat#ab18251), (Anti-SOX9 rabbit polyclonal antibody, Millipore Sigma, Cat#AB5535), (Anti-hSOX2 Goat polyclonal IgG, R&D Systems, Cat#AF2018). The following day, cells were washed with PBS 3 times and then incubated with secondary antibodies: (Donkey anti-mouse IgG, Dylight 488, Invitrogen, Cat#SA5-10166), (Donkey anti-rabbit IgG, AlexaFluor Plus 594, Invitrogen, Cat#A32754), (Donkey anti-goat 594 IgG, Invitrogen, Cat#A11058), (Donkey anti-rabbit IgG, Dylight 488, Invitrogen, Cat#SA5-10038), Donkey anti-mouse Alexa Fluor 647, Invitrogen, Cat#A31573), (Alexa Fluor 568 goat anti-rat IgG, Invitrogen, Cat#A11077) (Alexa fluor 568 Phalloidin, Invitrogen, Cat#A12380), and with DAPI in blocking solution for 30 minutes. Cells were washed with PBS 3-5 times before imaging.

### Western blot analysis

Cells were harvested after PBS washes in RIPA Lysis Buffer (89901, Thermo Fisher Scientific) supplemented with protease inhibitor cocktail (78425, Thermo Fisher Scientific), followed by sonication and centrifugation. Protein concentration was measured by the bicinchoninic acid (BCA) kit (23225, Thermo Fisher Scientific), resolved on 4-20% Mini-PROTEIN^â^ TGX^TM^ Precast Protein Gels (4561093, BIO-RAD), and transferred to a 0.2mm nitrocellulose membrane. The membrane was blocked for 30 minutes at room temperature in 1x TBS with 0.1% Tween 20 (TBS-T) containing 5% BSA, then probed with primary antibodies. Immunoblotting was performed with primary antibodies: (Anti-SOX9 rabbit polyclonal antibody, Millipore Sigma, Cat#AB5535 (1:500 dilution)), GAPDH mouse monoclonal antibody (0411), Santa Cruz Biotechnology Inc, Cat#sc-47724 (1:2000 dilution)) at at 4°C overnight. Next day, the blots were washed in PBST for five times and incubated with secondary antibodies: (IRDye 680RD donkey anti-rabbit, LiCOR, #926-68073), (IRDye 800CW donkey anti-mouse IgG, LiCOR, #926-32212) for one hour at room temperature. Image acquisition was performed using the LI-COR Odyssey Fc.

### Histopathology and immunohistochemistry

Formalin-fixed tissue samples were sent to the Tissue Management Shared Resource core facility to obtain Hematoxylin and Eosin (H&E) stained sections as well as paraffin-embedded (FFPE) tumor sections of 4-mm thickness. Specific protein expressions were visualized by immunohistochemistry (IHC) for further analysis. Briefly, tissue sections were de-paraffinized with xylene (5 minutes, twice) then rehydrated through an ethanol/PBT (PBS with 0.1% (vol/vol) Tween-20) gradient (3-minute washes in each of 100% (twice), 95%, 70%, 50%, and PBT). The hydrated tissue sections were boiled for 30 minutes at 106°C - 110°C using a TintoRetriever pressure cooker (BSB7087, BioSB) in diluted ImmunoDNA Retriever 20X with citrate solution (BSB0022, BioSB), (Final 5X concentration). After the tissue sections cooled down, they were washed in PBT for 5 minutes before blocking for 20 minutes with blocking serum (PBT: Donkey Serum (D9663-10ML, MilliporeSigma), 10% Triton X-100, Glycine 1M (1610718, BIO-RAD)). The tissue sections were incubated with primary antibodies diluted to 1:200: (Anti-SOX9 rabbit polyclonal antibody, Millipore Sigma, Cat#AB5535), (Anti-hSOX2 Goat polyclonal IgG, R&D Systems, Cat#AF2018), (KRT5: Cytokeratin 5 (G-2) mouse monoclonal antibody, Santa Cruz Biotechnology Inc, Cat#377431), (NKX2.1: TTF-1 (H-190) rabbit, Santa Cruz Biotechnology Inc, Cat#13040) and DAPI (DAPI dilution (1:10,000)-Stock DAPI concentration 1 mg/mL) diluted in blocking serum and incubated at 4°C overnight. Next day, the slides were washed in PBT twice and incubated with secondary antibodies for one hour at room temperature. Next the slides were washed twice in PBT for 5 minutes and mounted with Aqua-Poly/Mount (18606-20, Polysciences) and analyzed by microscope (BZ-X810, Keyence).

### High-throughput scratch wound cell migration assay with imaging

For all scratch wound cell migration assays, 50,000 cells were seeded onto bovine collagen (125-50, CELL APPLICATINS INC) or Matrigel-coated 96-well microplates and incubated at 37 °C with 5% CO_2_ incubator for 24 hours. Homogeneous linear scratches were made using IncuCyte^®^ 96-well Wound-maker (4563, Sartorius). The wounded cells were washed 3 times with PBS pH 7.4 to remove the detached cells and then 100 μL of medium was added. Images of the wounds were automatically acquired within the CO_2_ incubator by IncuCyte^®^ SX5 live-cell analysis system (Sartorius). Images were captured every 1-2 hours for the duration of the experiment. Images were analyzed by defining a scratching mask and a cell confluence mask using a software algorithm on the IncuCyte^®^ Scratch Wound Analysis Software Module (9600-0012, Sartorius).

### High-throughput scratch wound invasion assay with imaging

For wound invasion an open wound area was created in the cell monolayer using the IncuCyte^®^ 96-well Wound-maker (4563, Sartorius) and washed 3 times with PBS pH 7.4 to remove the detached cells. After removing any detached cells, use a pre-chilled cool box to equilibrate the plate at 4°C for 5 minutes before carefully aspirating the cold medium. Diluted Matrigel^®^ Growth Factor Reduced (GFR) was added to the appropriate wells and placed into the cell culture incubator for 30 minutes. Then 100 μL of medium was added to the appropriate wells and place the plate into the IncuCyte^®^ SX5 live-cell analysis system (Sartorius). Images were captured every 2 hours for the duration of the experiment. Images were processed by defining cell density of the wound using a software algorithm. Data analysis was performed using the IncuCyte^®^ Scratch Wound Analysis Software Module (9600-0012, Sartorius).

### Immunofluorescence staining

About ∼40,000 cells were grown on 35mm glass-bottom cover dishes (P35G-1.5-14-C, MatTek) first coated with bovine collagen solution (125-50, CELL APPLICATINS INC) for 1 hour. Wound inductions at T=0 were made using pipette-suction method. Cells were rinsed in PBS twice and fixed with 4% paraformaldehyde diluted in PBS pH 7.4 for 1 hour at room temperature. Cells were permeabilized with 0.5% Triton X-100 in PBS for 5 minutes and incubated in blocking solution (5% Donkey serum and 0.5% Triton X-100 in PBS) for 30 minutes at room temperature. Cells were incubated with the following primary antibodies at concentrations of 1:500 or 1:250 diluted in blocking solution: (KRT5: Cytokeratin 5 (G-2) mouse monoclonal antibody, Santa Cruz Biotechnology Inc, Cat#377431), (KRT14 rabbit polyclonal antibody, Invitrogen, Cat#PA5-99310), (CD133 (prominin-1) rat monoclonal antibody (13A4), Invitrogen, Cat#14-1331-82), Anti-E-cadherin purified mouse antibody, BD Biosciences, Cat#610182), Vimentin (D21H3) XP Rabbit monoclonal antibody, Cell signaling, Cat#5741), Alpha tubulin rabbit polyclonal antibody, Abcam, Cat#ab18251), (Anti-SOX9 rabbit polyclonal antibody, Millipore Sigma, Cat#AB5535), (Anti-hSOX2 Goat polyclonal IgG, R&D Systems, Cat#AF2018). The following day, cells were washed with PBS 3 times and then incubated with secondary antibodies: (Donkey anti-mouse IgG, Dylight 488, Invitrogen, Cat#SA5-10166), (Donkey anti-rabbit IgG, AlexaFluor Plus 594, Invitrogen, Cat#A32754), (Donkey anti-goat 594 IgG, Invitrogen, Cat#A11058), (Donkey anti-rabbit IgG, Dylight 488, Invitrogen, Cat#SA5-10038), Donkey anti-mouse Alexa Fluor 647, Invitrogen, Cat#A31573), (Alexa Fluor 568 goat anti-rat IgG, Invitrogen, Cat#A11077) (Alexa fluor 568 Phalloidin, Invitrogen, Cat#A12380), and with DAPI in blocking solution for 30 minutes. Cells were washed with PBS 3-5 times before imaging.

### siRNA/shRNA Knockdown for migration/invasion studies

Lentiviral packaging kits (TR30037) and shSox9 constructs were purchased from OriGene (TL309170A-D). siRNA knockdown of SOX9 were done in 6-well plates transfected at 50%-70% confluency using 50 nM Ambion silencer select siRNA, and negative control (Thermo Fisher Scientific). Transfection was performed using Lipofectamine RNAiMAX reagent (Thermo Fisher Scientific) according to manufacturer’s protocol. After 24 h, the medium was replaced, and either analyzed for migration via replating into 96-well plates or after additional 48 h cell lysates were collected and analyzed for migration by immunoblotting.

## Acknowledgements

We acknowledge all present and past members of the Osborne Lab and current members of the Cobb and Minna Lab, particularly, Mike Peyton for cells and reagents. We also acknowledge Joe Albanesi, Rolf Brekken, and our Beloved David Mangelsdorf for critical feedback on all versions of manuscript. We thank Dionne Ware for administrative help. We acknowledge the assistance of the University of Texas Southwestern Animal Resource Center for tissue management and initial pathology. Initial funding for this project included CPRIT (Cancer Prevention Research Institute of Texas) start-up grant number, RR210016 and the V Foundation grant number V2021-028. Current funding: NIH/NIGMS 1R35GM160161. S.F.L. was supported by Cancer Prevention and Research Institute of Texas (CPRIT) Pre-doctoral Training Grant number, RP210041. B.K. and I.T. were partially funded by CPRIT Post-doctoral Training Grant number, RP210041 and Welch Grant, I1243.

