## Supplemental Figures for "SOX9 upregulation at pre-migratory stages determines invasion/migratory potential in non-malignant and malignant cells"

### Supplemental Fig. 1

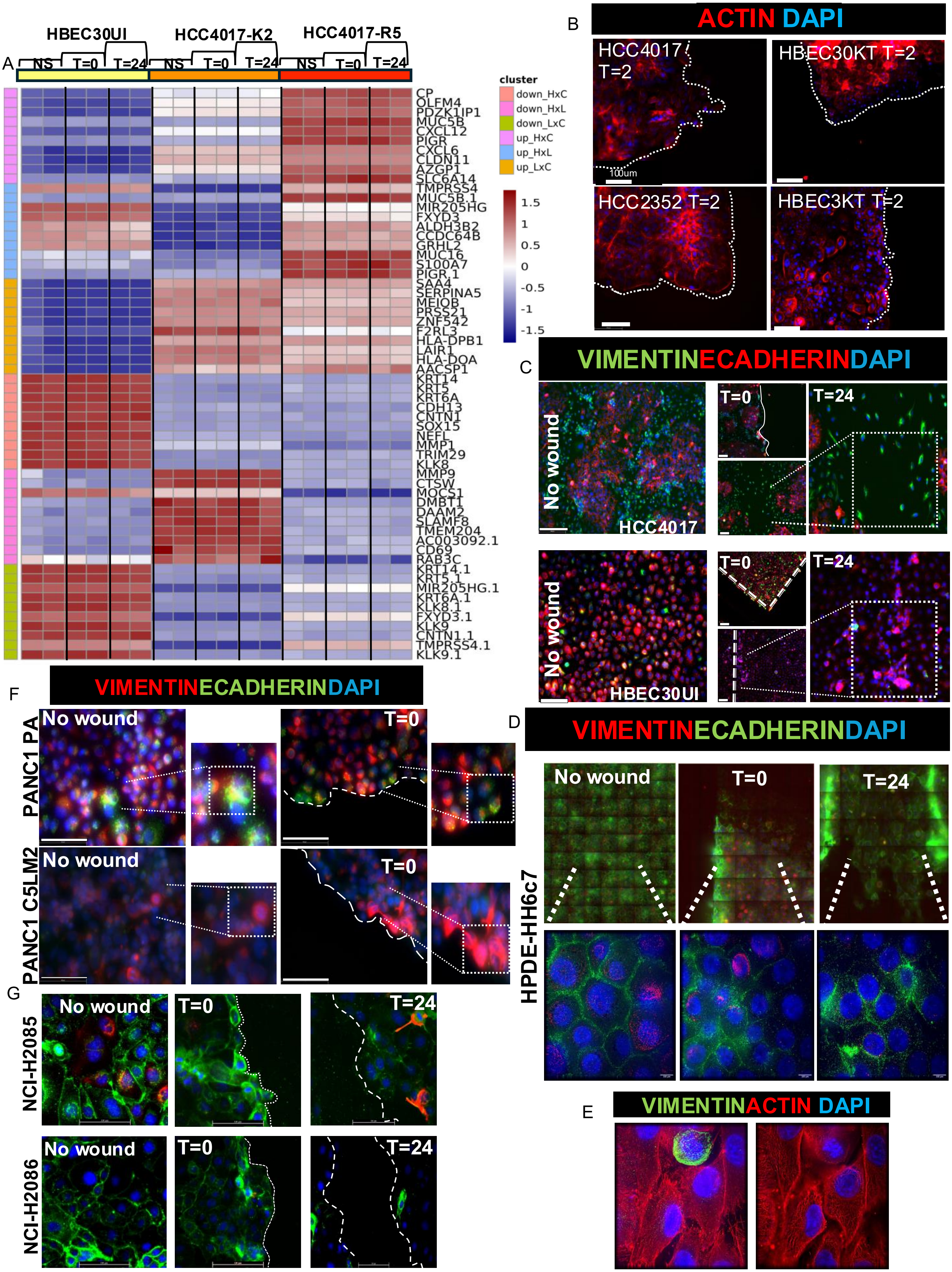

**Supplemental Fig. 1 Cytoskeletal components are similarly engaged during migration in normal and cancer cells.** A) Heat map of differentially expressed genes (DEGs) from RNA-sequencing of cells at confluence(NS), wound induction (T=0) and wound resolution (T=24). B) Lung cancer cell lines (HCC2352 and HCC4017) and normal immortalized lung cell lines (HBEC30KT and HBEC3KT) were paraformaldehyde (PFA)-fixed two hours post-wound induction (T=2) and stained for phalloidin (actin) and DAPI. Scale bars = 100µm. C) Matched cancer/normal pair HCC4017 and HBEC30UI isolated from same patient were PFA-fixed and stained at confluence (no wound), wound induction (T=0) and wound resolution (T=24). D) Top) Snap-shot images of representing tiled whole field-of-view of normal pancreatic ductal epithelial cells (HPDE clone HH6c7) cells fixed at confluency (no wound; NS) and wound-induction (time zero; T=0) and wound resolution (time 24 hours). High-resolution images in bottom panels were taken of boxed areas then deconvolved using SoftWoRx tools for OMX imager High resolution magnification (60X). E) High resolution images of HCC4017 at 24 hours. Images were deconvolved using SoftWoRx tools for OMX imager. High resolution magnification (60X). F) Images of PFA-fixed isogeneic pancreatic cancer cells isolated from pancreas (PANC1) and liver metastasis (PANC1-C5LM2). G) Images of PFA-fixed lung adenocarcinoma cells isolated from same patient from primary lung (NCI-2085) and lymph node metastasis (NCI-H2086). Cells from Panels (C-G) were stained for Vimentin, E-Cadherin, and DAPI. Scale bars = 100 µm. Images C, F, and G were taken on Leica DMC 4500 microscope, and analyzed using Leica Application Suite software. All immunofluorescent images were done a minimum of n=3 in the PANC1 and HPDE cell lines.

**Supplemental Fig. 2 RNA-sequencing of HBECs and HSAECs**
Heatmaps of selected genes from RNA-seq, demonstrating high expression of cytokeratin proteins associated with basal cell signature

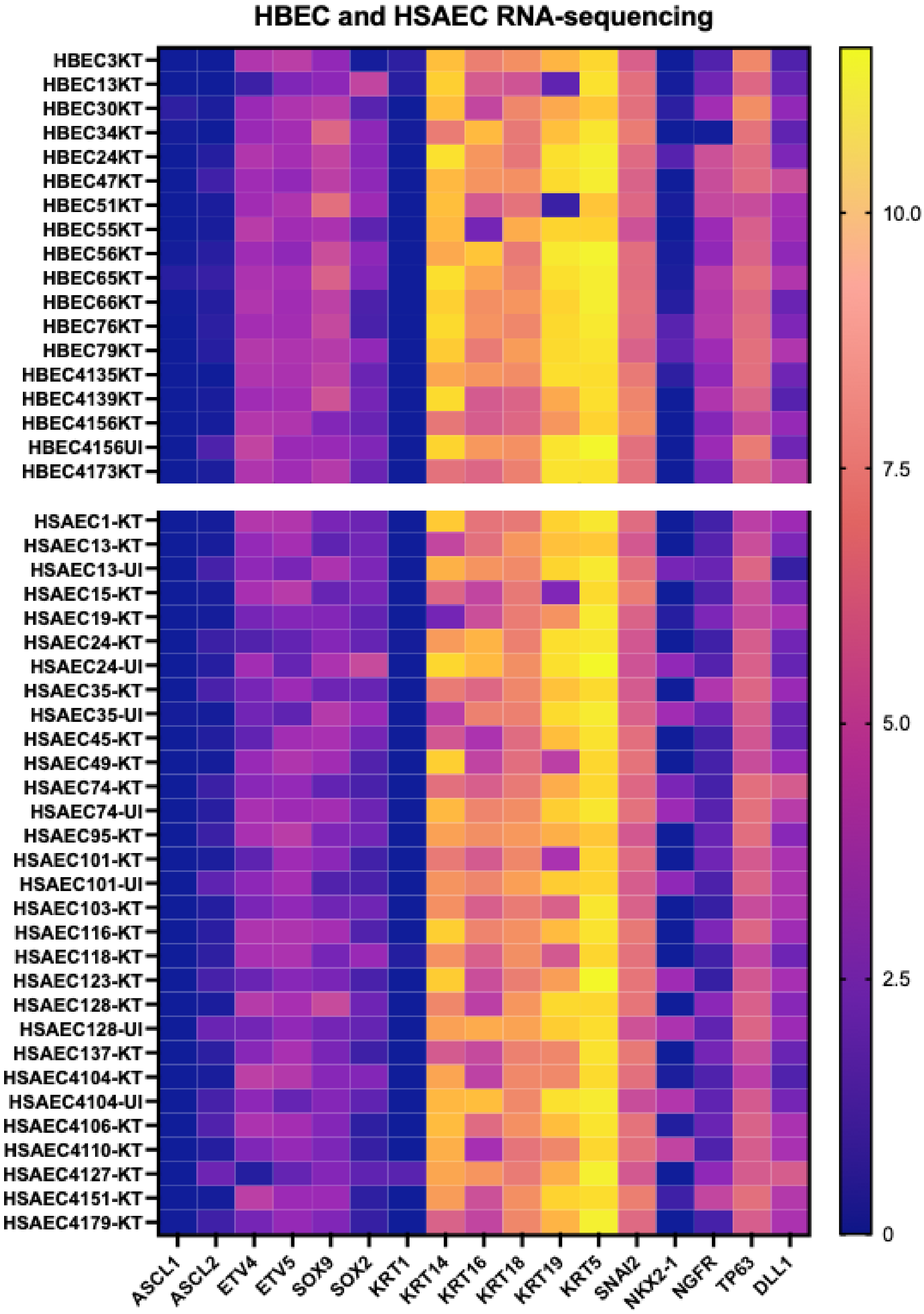

### Supplemental Fig. 3 SOX9 marks migrating cells at leading edge of wound

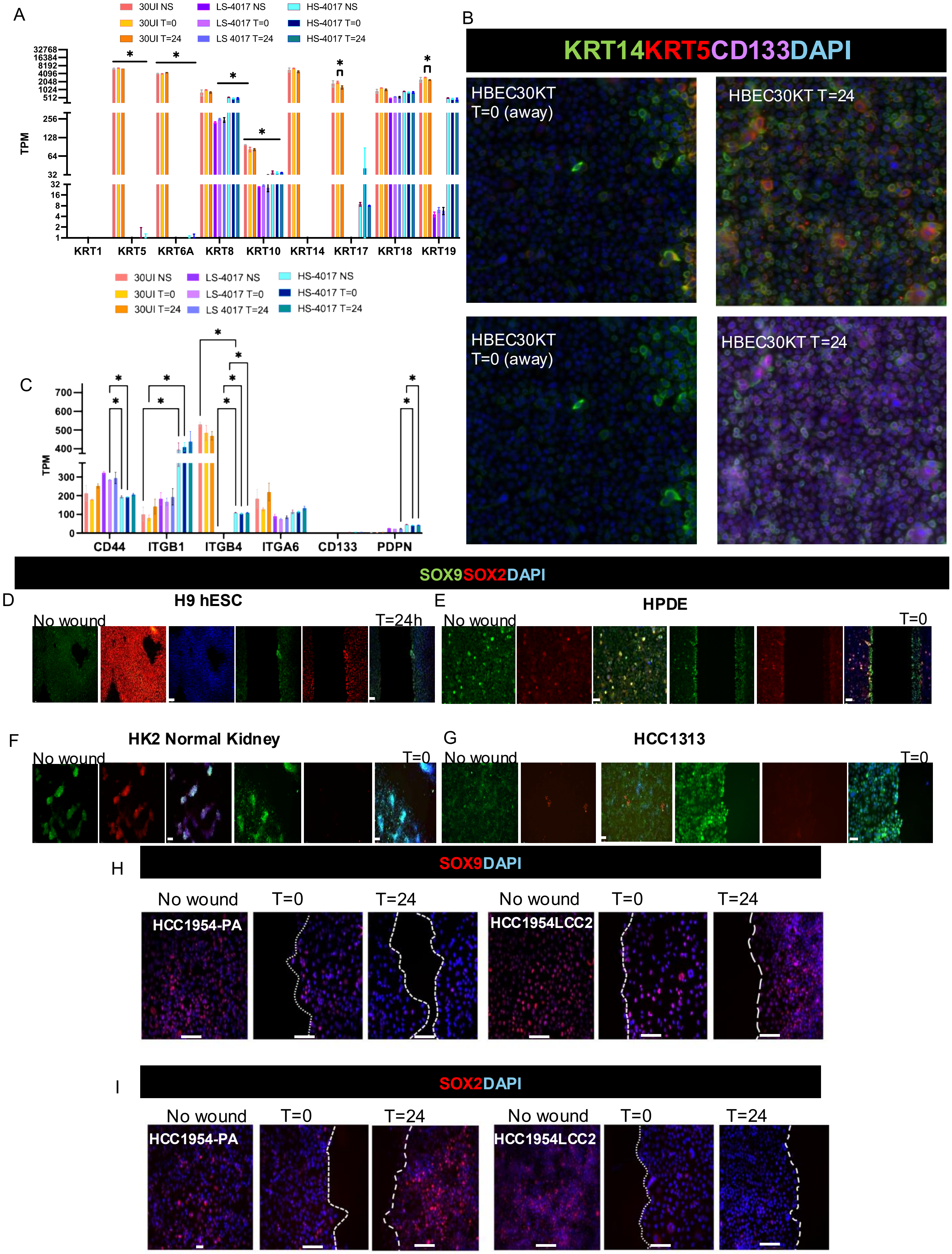

Supplemental Fig. 3 **SOX9 marks migrating cells at the leading edge of wound in normal and cancer cells** A) RNA expression from RNA-seq of several of the genes that make up the keratinization/cornification signatures. B) Tiled snap-shot images of paraformaldehyde (PFA)-fixed HBEC30KT cells – Left panel: at wound induced (T=0) away from the scratch showing expression is only at the leading edge; Right panel: at wound closure (T=24 hours) stained for KRT14, CD133, and KRT5. C) RNA expression from RNA-seq of several of the genes that make up the basal cell signatures. Images of PFA-fixed cells: D) embryonic stem cells H9 E) normal pancreatic ductal epithelial (HPDE), F) normal kidney epithelial cells HK2 G) HCC1313 lung squamous carcinoma cells H) HCC1954 primary breast carcinoma I) HCC1954 Latent brain metastases No wound and T=0 (T=24, only in the breast cancer cell lines) conditions stained for SOX9 and SOX2. All images were taken on Leica DMC 4500 microscope and analyzed using Leica Application Suite software. Scale bars = 100 µm.

### Supplemental Fig. 4 Loss of SOX9 inhibits migration in cancer cells but not normal cells

A

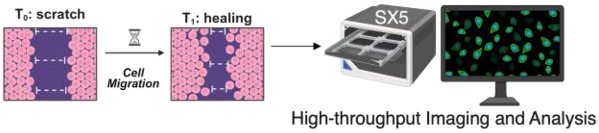



B

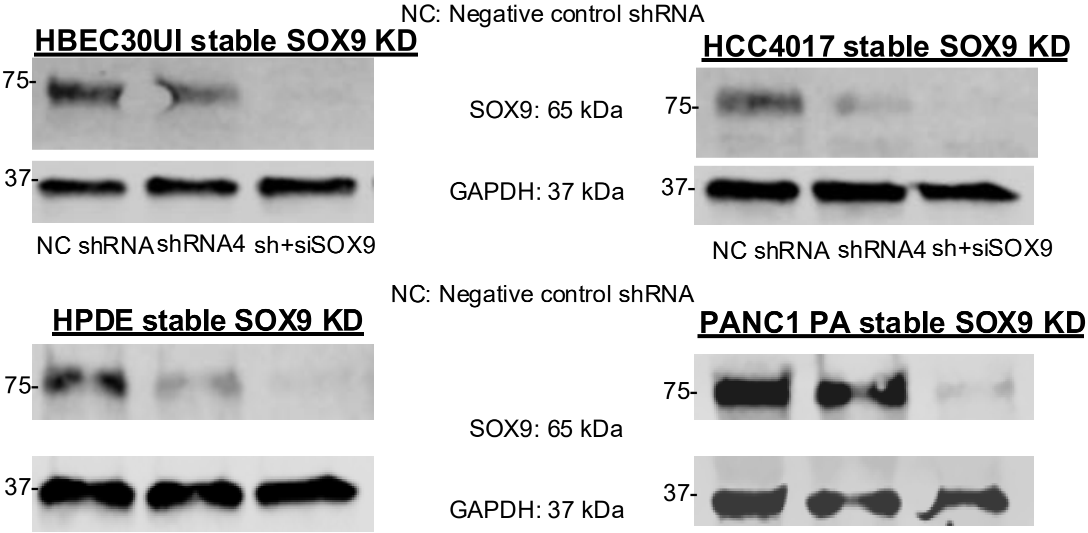



C

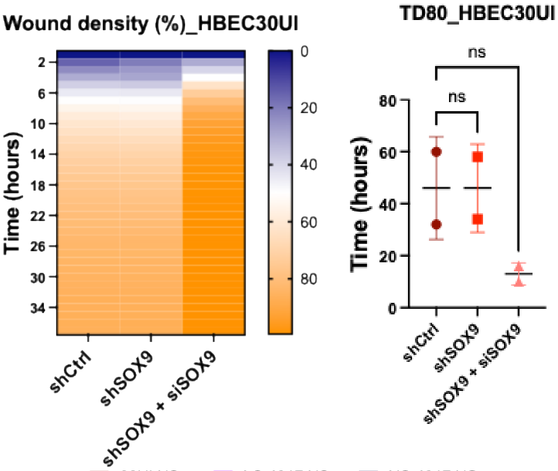



D

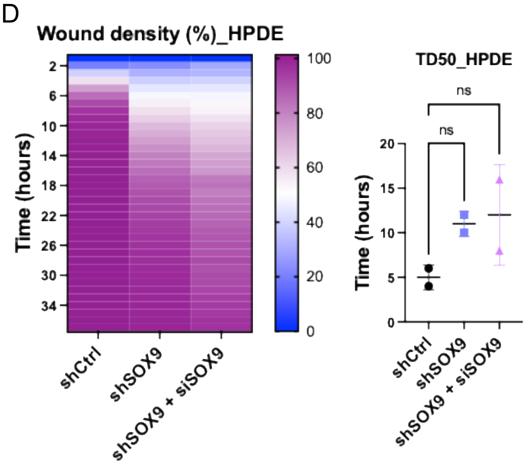



E

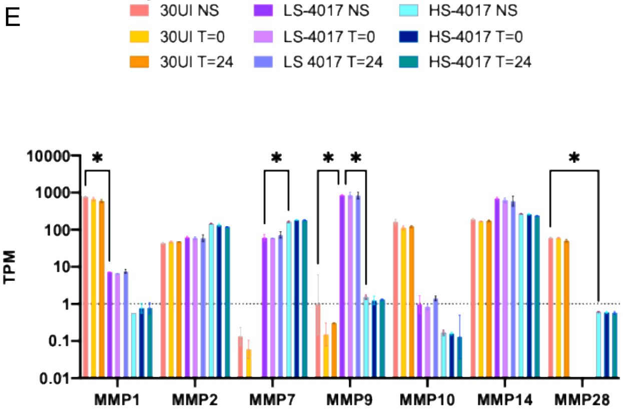

Supplemental Fig. **4 Loss of SOX9 inhibits migration in cancer cells but not normal cells**

A) Schematic illustration of high-throughput migration/invasion screen using the SX5 Incucyte® Live cell imaging instrument and analysis by the Sartorius cell migration software application. 50,000 cells were plated in collagen-coated 96-well plate (Corning, 3595) and/or Incucyte® Imagelock 96-well Microplate (Sartorius, BA-04856). Wounds were induced in all wells using the Incucyte® 96-well wound maker. C and D) Heatmaps (Left) depict the invasion rate of C) HBEC30UI D) HPDE. Dot plots (Right) represent the TD80 and TD50 respectively. Immunoblots of lysates from HBEC30UI; HPDE; HCC4017; PANC1 from negative control cells, stable cells expressing shSOX9 and stable cells expressing shRNA and transiently transfected siSox9 blotted for SOX9 and GAPDH as loading control.

### Supplemental Fig. 5 Sox9 loss prevents epithelial cell differentiation-driven migration

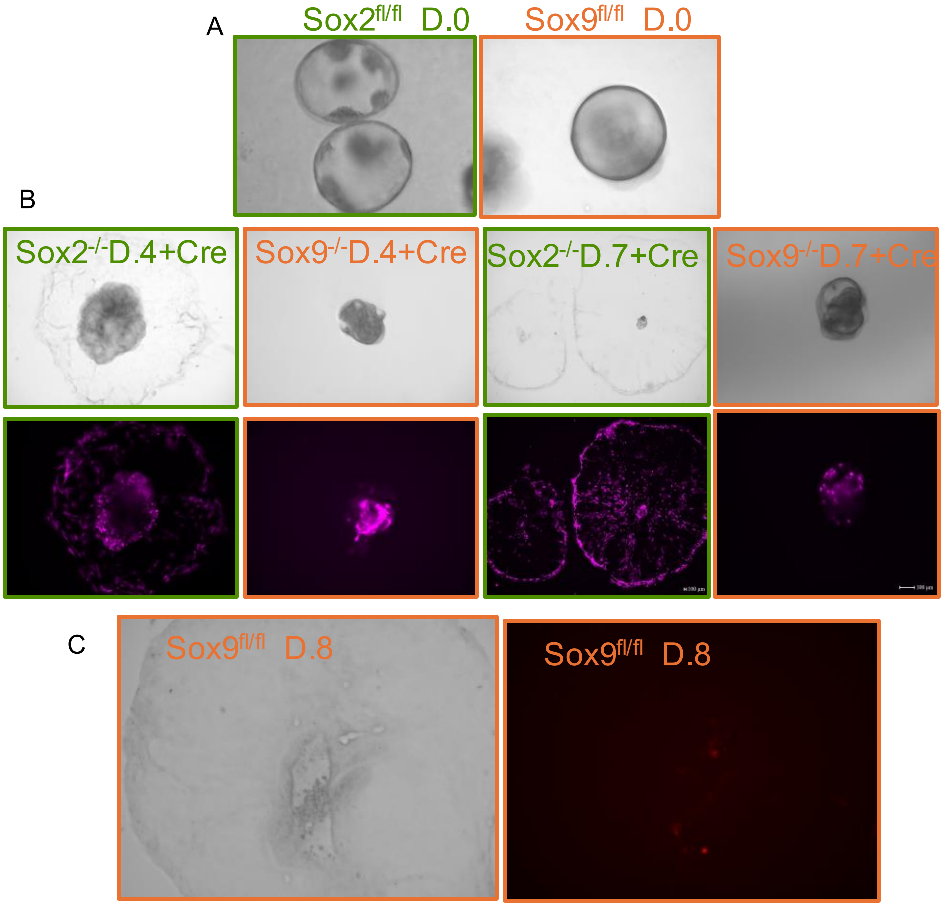



**Fig. 5** Tracheospheres were isolated from conditional Sox2 and Sox9 floxed mice and grown 3D ex vivo in Matrigel. Spheres were removed from Matrigel and plated 2D on Matrigel with retinoic acid to induce differentiation and migration. A) Representative spheres that formed from pre-adenoviral induction. B) Sox2 and Sox9 floxed spheres infected with adenoviral Cre. C) A single Sox9 floxed sphere that was able to differentiate, but did not express mCherry.
